# ARShift: A Nonparametric Test for Taxon Co-clustering in Spatial Microbiome Data

**DOI:** 10.64898/2026.12.14.772978

**Authors:** Asmita Roy, Ruoqian Liu, Benjamin Grodner, Sarah Samorodnitsky, Daxuan Deng, Iwijn De Vlaminck, Wodan Ling, Didong Li, Ni Zhao

## Abstract

Advances in spatial imaging technologies now allow the measurement of spatial locations of individual microbial cells within their native tissue microenvironment. Testing whether two taxa co-cluster is an important first step toward understanding microbial spatial organization, but appropriate statistical tools are lacking. Random labeling, widely used in spatial proteomics, permutes taxon labels among cell locations and thereby destroys the colonies that each taxon forms on its own, which can lead to misleading conclusions. Random shift tests, which keep one taxon locations fixed and shift the other to generate replicates, preserve this within-taxon clustering, but existing versions are either undefined or underpowered on the irregularly shaped windows typical of imaging data. We propose `ARShift`, an Area-corrected Random Shift test that standardizes bivariate *K* functions obtained from the original data and random shift replicates by the area of the window on which they are computed, and compares them across spatial scales using a global envelope test. In simulations, `ARShift` maintained type I error control and substantially improved power, particularly on irregular windows. Applied to HiPR-FISH images of peri-implant biofilms, `ARShift` detected more co-clustered genus pairs than existing methods. *Post hoc* tests revealed that *Lautropia* and *Veillonella* co-clustered more often in health compared to mucositis.

## 1 Introduction

The human microbiome plays an important role in host health, and its imbalance has been linked to a wide array of conditions, including gastrointestinal [Li et al., 2024, Yang et al., 2024], neurological [Zhou et al., 2023, Xia et al., 2023], and metabolic [Chen et al., 2024, Wu et al., 2024] disorders. To date, this imbalance has been studied almost exclusively through sequencing-based profiling, such as 16S rRNA sequencing or shotgun metagenomic sequencing, in which the bacteria in a sample are pooled and sequenced together. As the sample is homogenized before sequencing, these technologies provide no spatial information. They simply record which taxa are present and their abundance level, but not where individual cells are located or which taxa reside next to one another. However, such spatial arrangement is biologically meaningful, because bacteria interact primarily with their immediate neighbors [Dal Co et al., 2020], and communities with similar composition may interact differently depending on their spatial organization. This is particularly evident in biofilms, where the arrangement of taxa shapes cooperation and competition among cells [Nadell et al., 2016, Grodner et al., 2024], and in tumors, where infiltrating bacteria are not randomly distributed but concentrate in distinct microniches [Galeano Niño et al., 2022].

Recent advances in spatially resolved technologies have enabled the direct characterization of microbiome spatial organization using imaging-based [Shi et al., 2020] and sequencing-based approaches [Sheth et al., 2019, Lötstedt et al., 2023]. Among these, High-Phylogenetic-Resolution microbiome mapping by Fluorescence In Situ Hybridization (HiPR-FISH) provides, after image acquisition and preprocessing, the taxonomic identity and two-dimensional coordinates of each detected microbial cell. Thus, the spatial distribution of each taxon can be naturally represented as a spatial point pattern.

One such dataset is described in Grodner et al. [2024], which used HiPR-FISH to map the spatial organization of subgingival biofilms collected around dental implants. The original study included donors with healthy implants, peri-implant mucositis, or peri-implantitis. Peri-implant mucositis is a reversible inflammation of the soft tissue around an implant [Heitz-Mayfield and Salvi, 2018]. Eighteen prevalent bacterial genera were targeted, generating spatial maps of individual microbial cells within each biofilm sample. The study discovered distinct bacterial spatial organization across clinical groups. Specifically, the authors observed that healthy biofilms consisted of small, well-mixed patches of different genera, whereas mucositis and mild peri-implantitis biofilms contained larger single-genus patches with sharp borders, and moderate/severe peri-implantitis biofilms showed a mixture of both patterns.

In this paper, we are interested in a related problem. Existing oral biofilm literature [Kolenbrander et al., 2002, 2010] posits that biofilm bacteria form complex inter-taxa networks via cellular co-clustering. We aim to develop a formal test to determine whether a selected pair of taxa co-cluster more often than expected under a null model of chance spatial association.

A number of summary statistics have been proposed in spatial literature to describe co-clustering between two types of points, including nearest-neighbor-based measures [Ceyhan, 2009] and the cross-type pair correlation function [Baddeley et al., 2025]. Among these, the bivariate (cross-type) Ripley’s *K* function [Ripley, 1976] (and its transformed version such as Besag’s L [Besag, 1977]) is arguably the most popular. Let Φ and Ψ denote the point patterns formed by the cells of taxa *X* and *Y*, and let *λ*_Φ_(*λ*_Ψ_) denote the intensity (expected number of cells per unit area) of Φ(Ψ). Then the bivariate *K* function at radius *r* is defined as

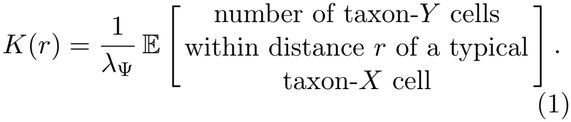

Dividing by *λ*_Ψ_ removes the dependence on the overall abundance of taxon *Y*, so that *K*(*r*) reflects only how taxon-*Y* cells are arranged around taxon-*X* cells. In practice, *K*(*r*) is estimated by counting pairs of taxon-*X* and taxon-*Y* cells within distance *r* of each other, with a correction for edge effects (Section 5). If the two taxa are distributed independently of each other, *K*(*r*) = *πr*^2^; values above *πr*^2^ indicate co-clustering at scale *r*, and values below indicate segregation.

Testing whether two taxa co-cluster requires comparing the observed *K* function with its distribution under a null hypothesis of no association. In the spatial statistics literature, this independence can be formulated as either *random labeling* or *independent superposition* [Goreaud and Pélissier, 2003]. Under random labeling, the cells of both taxa are regarded as a single point pattern, and the taxon labels are assigned to the observed locations at random. This hypothesis is tested by permuting the labels among the observed locations and recomputing the *K* function for each permutation, an approach widely used in spatial epidemiology [Diggle et al., 2005, 2007] and spatial proteomics [Wilson et al., 2021, Vu et al., 2022, Wrobel and Song, 2024].

However, *random labeling* is difficult to justify for microbial communities. Bacteria grow by cell division and therefore form colonies so that each taxon exhibits its own clustering [Mark Welch et al., 2019, Conwill et al., 2022, Marrec and Lehtinen, 2026]. Permuting labels destroys this within-taxon clustering. Goreaud and Pélissier [2003] note that under random labeling, the expected bivariate *K* function equals the *K* function of all cells pooled together. If the two taxa are independent but at least one is clustered within itself, this pooled *K* function can exceed *πr*^2^, so label permutation produces a reference that is too high. This leads to conservative tests if we are interested in co-clustering. Figure 1 shows an example in which random labeling leads to a misleading conclusion for clustered data.

**Figure 1:**
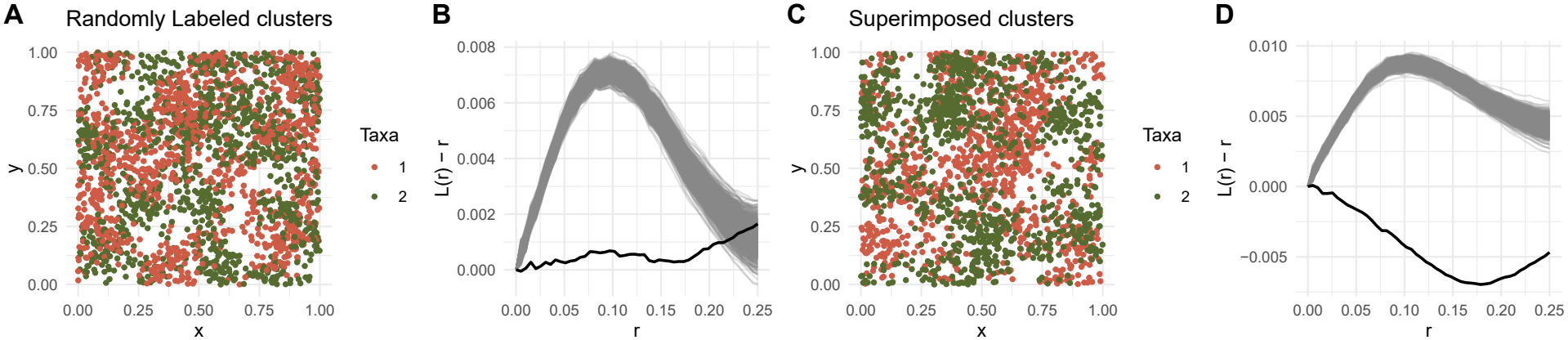
Random labeling generates incorrect distribution when points are clustered. (A) All points are generated from a single point process. Parent points are generated from a homogeneous Poisson process with *λ* = 100. Each parent has offspring count generated independently from Poisson with mean 20. Offsprings are placed by adding independently generated *N* (0, 0.05) jitter to the parent points. Each cluster is randomly assigned label 1 or 2 with equal probability, so that all cells in a cluster share the same label. (B) Centered *L* function (a transformed version of K) of the data in (A) (black) and of 999 random permutations of the individual point labels (gray). (C) Points were generated from two independent Thomas processes, each clustered on its own, and superimposed. In each process, parent points follow a Poisson process with intensity 50, each parent has a Poisson number of offspring with mean 20, and offspring are placed around their parent by adding independent normal displacements with mean 0 and standard deviation 0.05. (D) Centered *L* function of the data in (C) (black) and of 999 random permutations of the individual point labels (gray). In both settings each label forms its own clusters and the two labels are not associated, yet the observed function lies below the permutation curves, because permuting point labels mixes the two labels within each cluster.

On the other hand, *independent superposition* assumes that Φ and Ψ are generated by two independent point processes and then superimposed. Each process may be clustered, so each taxon can form its own colonies without any association between taxa [Henrys and Brown, 2009]. This makes independent superposition the more suitable null hypothesis when the two types are different species [Goreaud and Pélissier, 2003].

In practice, random shift is used to generate a reference distribution from an independent superposition null. In random shift, one taxon is kept fixed while the other is shifted by random vectors, which preserves each taxon’s clustering while randomizing their relative position [Lotwick and Silverman, 1982]. A summary statistic, such as the bivariate *K* function, is computed for the observed data and for each shifted dataset, and the observed value is compared with the shifted values to obtain a *p*-value.

Although simple in principle, random shift procedures face a practical complication. After Ψ is shifted, part of it falls outside the observation window, so the statistic can only be computed on the smaller region where the original and shifted windows overlap. As the variance of univariate [Guan and Sherman, 2007, Waagepetersen and Guan, 2009] and bivariate (Lemma 1) *K* function estimator decreases with window area, the shifted statistics have higher variance than the observed statistic computed on the full window. Ignoring this difference, as in the uncorrected random shift (NCShift), produces an overly wide reference distribution and a conservative test with reduced power. Alternatively, the minus correction (MCShift) computes both the observed and shifted statistics on an eroded sub-window that is contained in all overlap windows. This makes them directly comparable but discards a substantial fraction of the data, which leads to power loss. The torus correction (TorShift) avoids shrinking the window by wrapping shifted points back to the opposite edge [Lotwick and Silverman, 1982, Upton and Fingleton, 1985]. However, this procedure can only be defined for rectangular windows and creates artificial boundaries that distort the spatial structure of the shifted taxon [Fortin and Payette, 2002, Mrkvička et al., 2020], leading to type I error inflation. More recently, Mrkvička et al. [2020] proposed a variance correction (VCShift), which discards points falling outside the overlap window and instead standardizes each statistic by a kernel-regression estimate of its variance, with the goal that the statistics computed on overlap windows of different sizes become comparable without the artifacts of the torus. This approach has been shown to have substantial power loss for point processes [Mrkvička et al., 2020].

These limitations are particularly consequential for spatial microbiome data. Imaging-based samples, such as biofilms scraped from tissue surfaces typically have irregular boundaries due to tears and segmentation artifacts. Microbial taxa are also strongly clustered within themselves, and modeling the clustering structure parametrically for every taxon in every sample is impractical. Finally, a typical analysis tests all pairs of taxa in an image, which leads to a large number of tests, so any loss of power in individual tests is compounded by multiple testing correction. A test that is valid on irregular windows, preserves within-taxon clustering without a parametric model, and retains power is therefore needed.

Here we propose `ARShift`, an <u>A</u>rea-corrected <u>R</u>andom <u>Shift</u> test for co-clustering of two taxa. `ARShift` standardizes the observed and shifted *K* functions using the known rate at which their variance decreases with window area, making statistics computed on windows of different sizes directly comparable. In simulations, `ARShift` maintains the type I error near the nominal level on both rectangular and irregular windows while substantially improving power over existing random shift approaches. We applied `ARShift` to HiPR-FISH images of peri-implant biofilms [Grodner et al., 2024] and detected significant co-clustering patterns between taxa pairs in healthy and mucositis population. *Post hoc* analysis reveals differentially co-clustered taxa across two patient groups.

## 2 Results

### Overview of ARShift

`ARShift` is designed to test whether two point processes observed in the same region co-cluster more than expected if they were independent of each other. Let Φ and Ψ denote the point patterns of two taxa, each of which may be clustered on its own. We test

*H*_0_ : Φ and Ψ are independently superimposed, versus

*H*_1_ : Φ and Ψ are positively associated.

Association between the two taxa is summarized by the bivariate *K* function, evaluated over a range of radii *r*_1_, …, *r*_*J*_. To approximate its null distribution, `ARShift` keeps Φ fixed and shifts Ψ by random vectors *v*_1_, …, *v*_*B*_, which preserves the clustering of each taxon while randomizing their relative position (Figure 2). After each shift, the *K* function can only be computed on the region where the original and shifted windows overlap, which is smaller than the original window and varies across shifts, so the shifted functions are more variable than the observed one. `ARShift` corrects for this by centering each function and multiplying it by the square root of the area of its window, exploiting the fact that the variance bound of the *K* function decreases in proportion to window area (Lemma 1). The standardized observed function is then compared with the standardized shifted functions using the global envelope test [Myllymäki et al., 2017] for *p*-value calculation.

**Figure 2:**
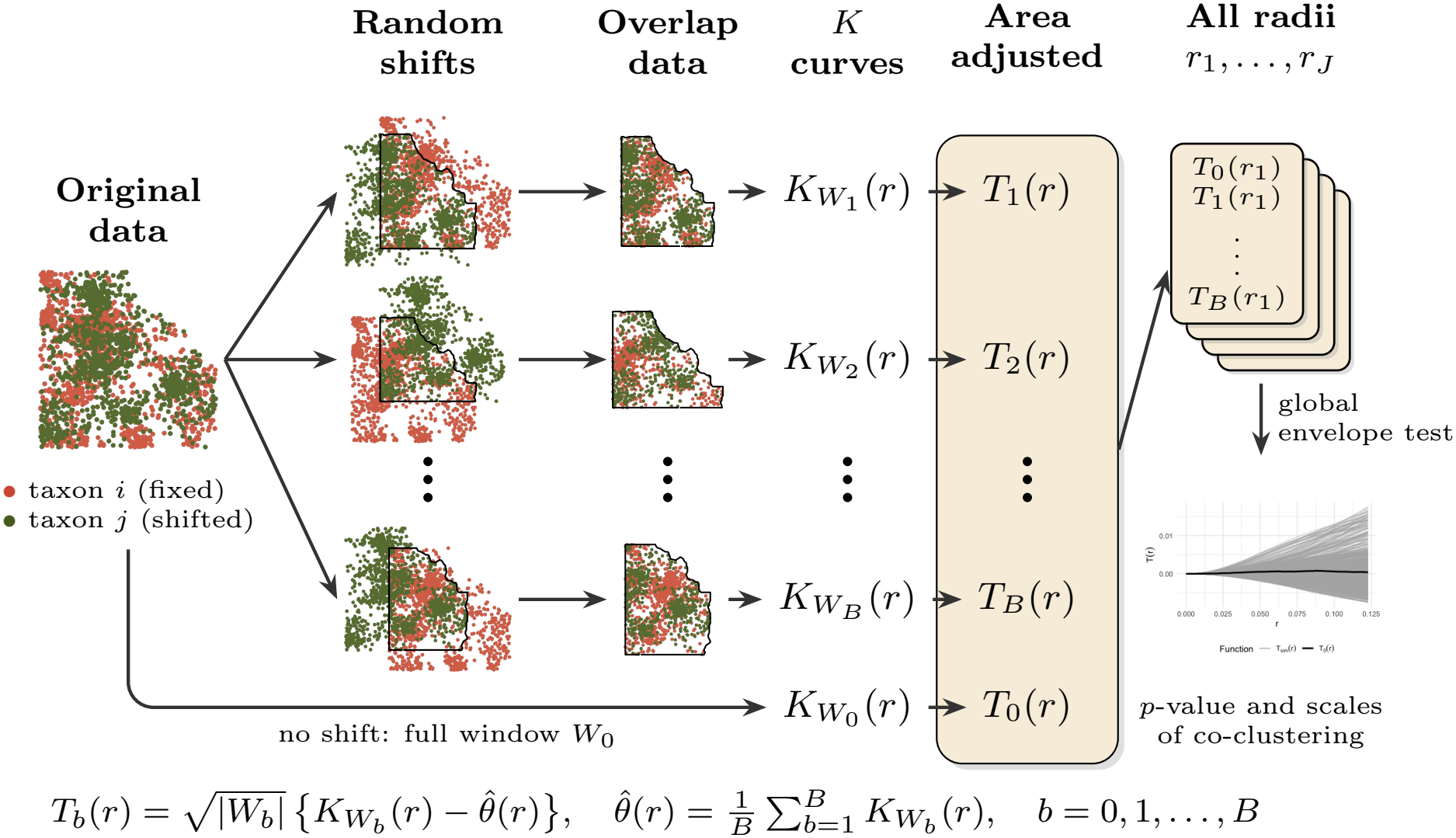
Schematic workflow of ARShift (area-corrected random shift). The observation window on the left is taken from an image in Grodner et al. [2024] and is also used as the irregular window in the simulations.

### ARShift shows increased power in simulation studies

We compared `ARShift` with NCShift, VCShift and TorShift on simulated data. In MCShift, a large number of random shift replicates had to be discarded due to absence of either taxon in the eroded intersection window. So we do not consider it further. Three classes of stationary clustered point processes (Table 2; Figure S1) were considered: Thomas processes, in which offsprings are normally distributed around Poisson parents, producing compact clusters; Neyman–Scott processes with a Cauchy kernel, producing scattered clusters; and log-Gaussian Cox processes with a Gaussian covariance function, representing clusters that arise from a heterogeneous random environment.

Each scenario was simulated on two observation windows. The first was the unit square [0, 1]^2^, the setting in which all methods, including the torus correction, are well defined. The second was an irregular window obtained by rescaling the observation window of an image from a peri-implant mucositis sample (represented in Figure 2), so that it reproduces the non-convex shape and irregular boundaries of the real data. Although TorShift is not designed for irregular windows, for the sake of comparison, it was applied on the bounding rectangle of the window, so that wrapped points could fall outside the sample region.

Table 1 summarizes the empirical type I error. `ARShift` never showed inflated type I error; its rejection rates ranged from 0.024 to 0.047 and fell within the Monte Carlo interval in 9 of 18 settings. The remaining settings were mildly conservative. In contrast, NCShift was conservative in all settings and VCShift in 16 out of 18 settings. TorShift showed inflated type I error for 3 settings in the rectangular window as well as for every single scenario on the irregular window.

**Table 1:**
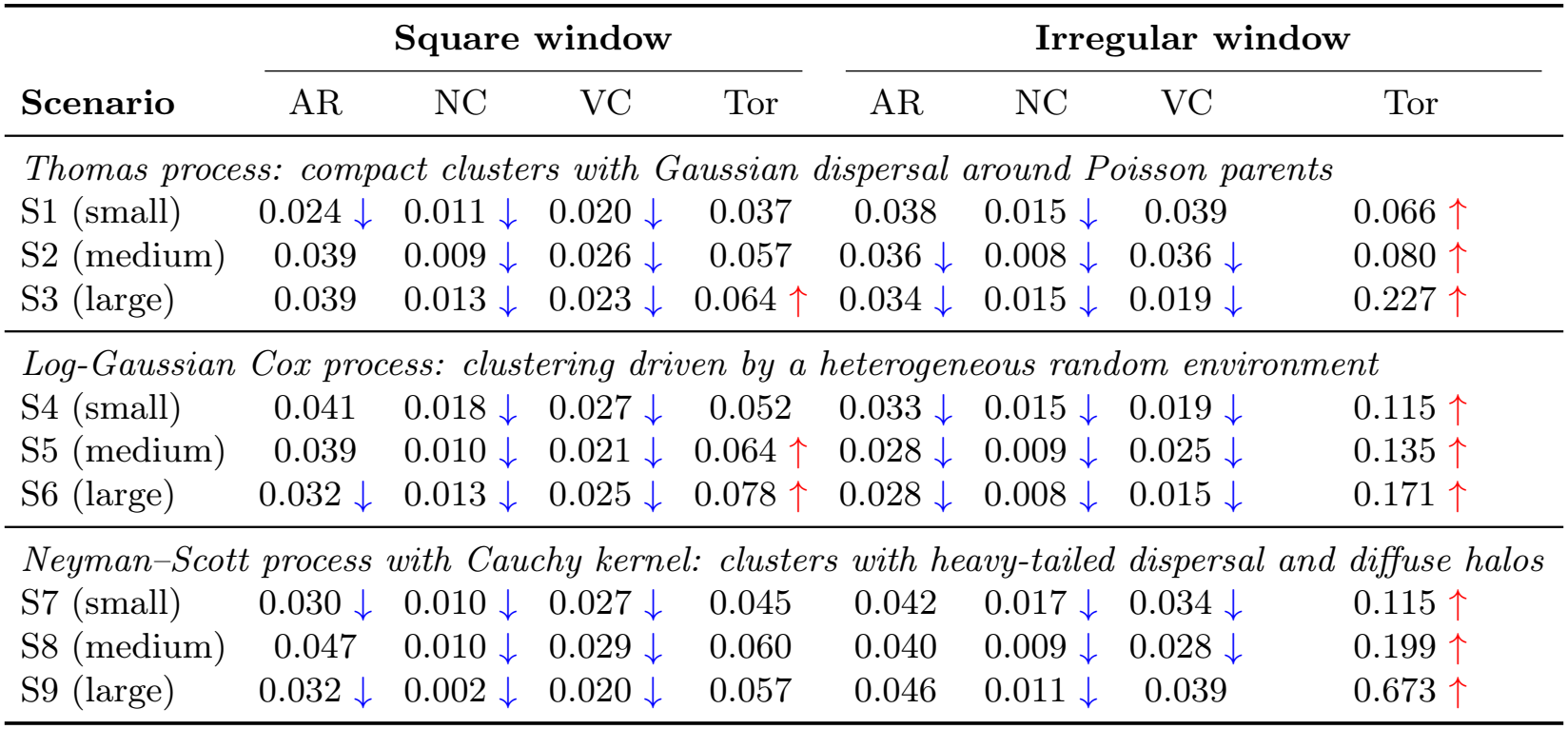
Simulation results, type I error. Empirical type I error of the random shift tests under the null hypothesis of independent superposition. AR, NC, VC, and Tor denote `ARShift`, NCShift, VCShift, and TorShift, respectively. Each row corresponds to one data-generating scenario (Table 2), with cluster scale increasing from small to large within each process. Results are shown for the unit square and for an irregular window derived from a peri-implant mucositis image. Each rejection rate is based on 1,000 simulated datasets, with *B* = 499 random shifts per test and nominal level *α* = 0.05; the 95% Monte Carlo interval for a test of exact size is (0.0364, 0.0635). Red upward arrows mark inflated type I error and blue downward arrows mark conservative tests; values on the interval boundary are unmarked.

Figure 3 shows the empirical power under the alternative scenarios P1–P9. In all settings, `ARShift` was more powerful than NCShift and VCShift.

**Figure 3:**
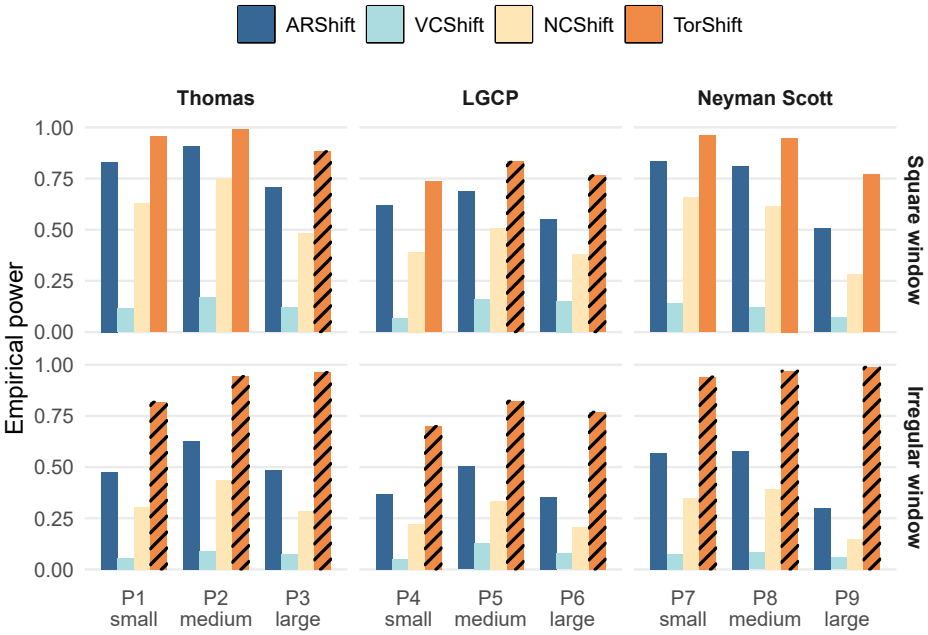
Simulation results, power. Empirical power for the alternative scenarios. Each rejection rate is based on 1,000 simulated datasets, with 499 random shifts per test. Patterned bars indicate power for methods that had inflated type I error in the corresponding null scenario. Because these tests are not valid in that setting, their power is not comparable to those of the other methods.

In the rectangular windows, TorShift was more powerful than `ARShift`, with an average power of 87.1% versus 71.6%. However, TorShift had inflated type I error in three of the corresponding null scenarios (S3, S5 and S6; Table 1), so its advantage partly reflects excess rejections. More importantly, whether TorShift controls type I error depends on the cluster structure and the shape of the window, which are unknown in practice, so it cannot be relied on in real data. NCShift had an average power of 52.1%, and VCShift was the least powerful at 12.7%.

In the irregular windows, TorShift had severely inflated type I error in every null scenario, so its power is not meaningful. Among the methods that controlled type I error, `ARShift` had the highest power in every scenario, averaging 47.3% compared with 29.8% for NCShift, while VCShift was the least powerful at 7.1%.

We additionally conducted simulations in which the points are more sparse or more dense with the same three types of point processes. The details of data generation, Type I error and power results are relegated to the Supplement (Tables S1, S2, S3, S4 and Figures S2, S3). The overall conclusions remain unchanged. `ARShift` did not show inflated type I error in any setting. As in the original simulations, it was mildly conservative in some settings, more often for sparse patterns (11 of 18 settings) than for the original (9 of 18) or dense patterns (4 of 18), consistent with the smaller number of cells available in each overlap window. NCShift remained conservative in all settings, and VCShift in most. In contrast, TorShift had inflated type I error on the irregular window in almost every setting, and the inflation increased with both point density and cluster scale. On the rectangular window, TorShift was inflated in three settings for the original patterns, in none for sparse patterns, and in three for dense patterns. The power result was also similar. `ARShift` was the most powerful or close to the most powerful among all approaches that controlled type I error, and the power gain was more substantial in irregular windows.

## 3 Application to Spatial Microbiome Data on Dental Biofilm

We applied `ARShift`, NCShift and VCShift to the HiPR-FISH dataset of Grodner et al. [2024], in which subgingival biofilms were collected by curette from around dental implants of donors diagnosed with peri-implant health, peri-implant mucositis, or peri-implantitis. The samples were stained with probes targeting 18 abundant and prevalent bacterial genera and imaged by confocal microscopy. Individual cells were segmented and assigned to genera based on their fluorescence spectra, yielding a map of cell locations and genus identities for each image. We processed the images following Liu et al. [2026], which yielded 14 images from peri-implant health and 19 images from peri-implant mucositis. As part of this preprocessing, the observation window of each image was defined as the region occupied by the biofilm, because the images contain empty regions without cells that would otherwise appear as artificial spatial structure. For this, we estimated the local density of cells of all genera via kernel smoothing, removed regions of low density and small isolated fragments, and delineated the remaining region by an *α*-convex hull [Pateiro-López and Rodríguez-Casal, 2010] to accommodate its irregular, non-convex shape. Since TorShift showed type I error inflation in all irregular window simulations, we did not include it in the real data analysis. We further restricted the analysis to the 14 genera present in all 33 images.

For each image, we tested all 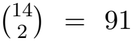 pairs of genera for co-clustering, with Benjamini–Hochberg correction across the pairs. Figure 4A shows the complete heatmap of p-values from `ARShift` for all images and taxa pairs. Figure 4B shows the total number of significant pairs (after multiple testing correction) detected by each method in each image. For seven images, no method detected any significant co-clustering (mucositis images 2, 3, 7, and 8, and healthy images 3, 4, and 8). Among the remaining 26 images, `ARShift` detected the largest number of significant pairs, or tied for the largest, in 25 images. VCShift detected slightly more pairs than `ARShift` in one image (mucositis image 5).

**Figure 4:**
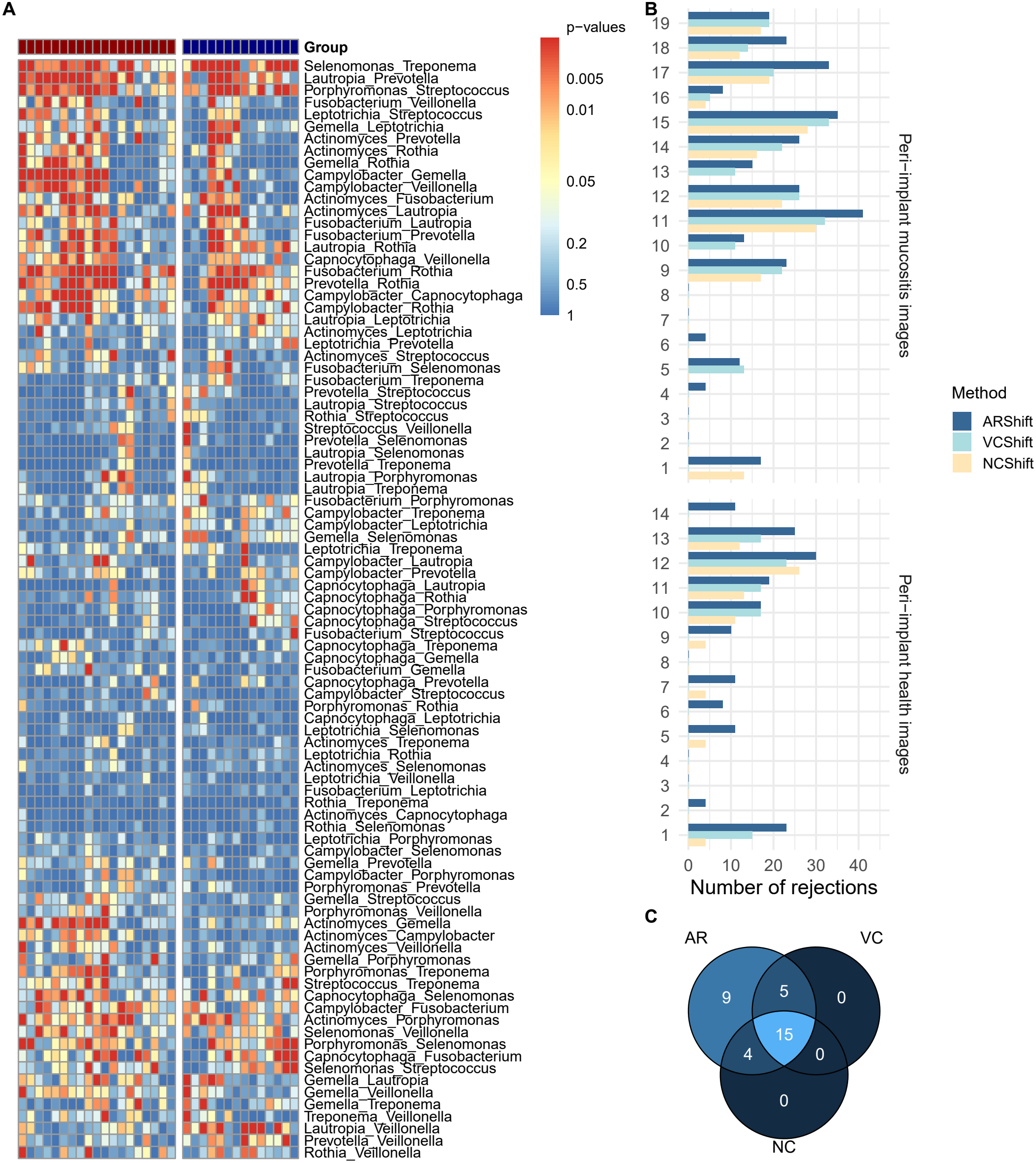
Analysis of dental biofilm data. A) p-value heatmap for all tests across all slides. Dark red annotation band indicates peri-implant mucositis images, navy indicates peri-implant health. B) Total number of significantly associated genus-pairs (out of 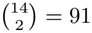) detected by `ARShift`, NCShift and VCShift in peri implant mucositis and peri implant health samples. C) Genus pairs detected by each method out of 91 tests in Image 17, peri implant mucositis. For B and C, multiple testing correction was implemented across 91 pairwise tests for each method within each slide.

To illustrate the differences among methods at the level of a single image, Figure 4C examines the results of Image 17 from peri implant mucositis. `ARShift` detected 33 co-clustered genus pairs in this image, compared with 20 for VCShift and 19 for NCShift (Figure 4C). `ARShift` detected every pair detected by VCShift and NCShift as well as an additional 9 pairs.

### Differential co-clustering between clinical groups

We next investigated whether co-clustering patterns differ between peri-implant health and mucositis. Co-clustering was heterogeneous across images (Figure 4A), but several features were apparent on visual inspection. Some pairs, such as *Selenomonas*–*Treponema, Lautropia*–*Prevotella*, and *Porphyromonas*–*Streptococcus*, co-clustered frequently in both groups, suggesting associations shared by peri-implant biofilms regardless of clinical status. Many other pairs rarely co-clustered in either group. Some pairs appeared to co-cluster mainly in one group: *Campylobacter*–*Gemella, Campylobacter*–*Veillonella*, and *Actinomyces*–*Gemella* were detected more often in mucositis images, and *Lautropia*–*Veillonella* and *Prevotella*–*Veillonella* more often in healthy images. On average, we discovered a greater number of significant pairs in the mucositis group compared to the healthy group (number of discoveries: 15.74 vs. 12.07), although this difference was not statistically significant (*t*-test, *p* = 0.36).

To assess these group differences more formally, we carried out a *post hoc* analysis of the image-level results, keeping in mind that `ARShift` itself is not designed for comparisons between groups. The analysis had three steps. First, for each genus pair, we applied the Benjamini–Hochberg (BH) procedure to the image-level *p*-values separately within each clinical group, and the pair was considered to co-cluster significantly in an image if its adjusted *p*-value was below 0.05. The detection proportion was the fraction of images in a group with an adjusted *p*-value below 0.05. Second, for each pair, we conducted 2999 permutations of the group labels (healthy versus mucositis) between images. For each permutation, we repeated the within-group BH adjustment and recalculated the difference in detection proportions. The permutation *p*-value was the fraction of permutations in which this difference met or exceeded the observed difference. Finally, we applied a second BH correction to the permutation p-values across all 91 genus pairs.

At a BH-adjusted threshold of 0.1, *Lautropia* and *Veillonella* showed differential co-clustering between two groups(Figure 5). *Lautropia*–*Veillonella*, as shown in Figure 5A, co-clustered in 9 of 14 healthy images (64%) but in none of the 19 mucositis images (Permutation test for difference in proportions had *p* = 0.00067; BH-adjusted *p* = 0.06). *Lautropia* is commonly detected in health-associated oral communities. *Veillonella* is a prevalent member of oral biofilms that participates in lactate cross-feeding and biofilm maturation. The two genera have been reported to co-occur in healthy individuals [Park et al., 2026]. The absence of this spatial association in mucositis is consistent with disruption of normal biofilm architecture during mucosal inflammation. Figure 5 (B, C) shows two example images from healthy and mucositis communities with significant and insignificant *Lautropia*–*Veillonella* clustering, respectively.

**Figure 5:**
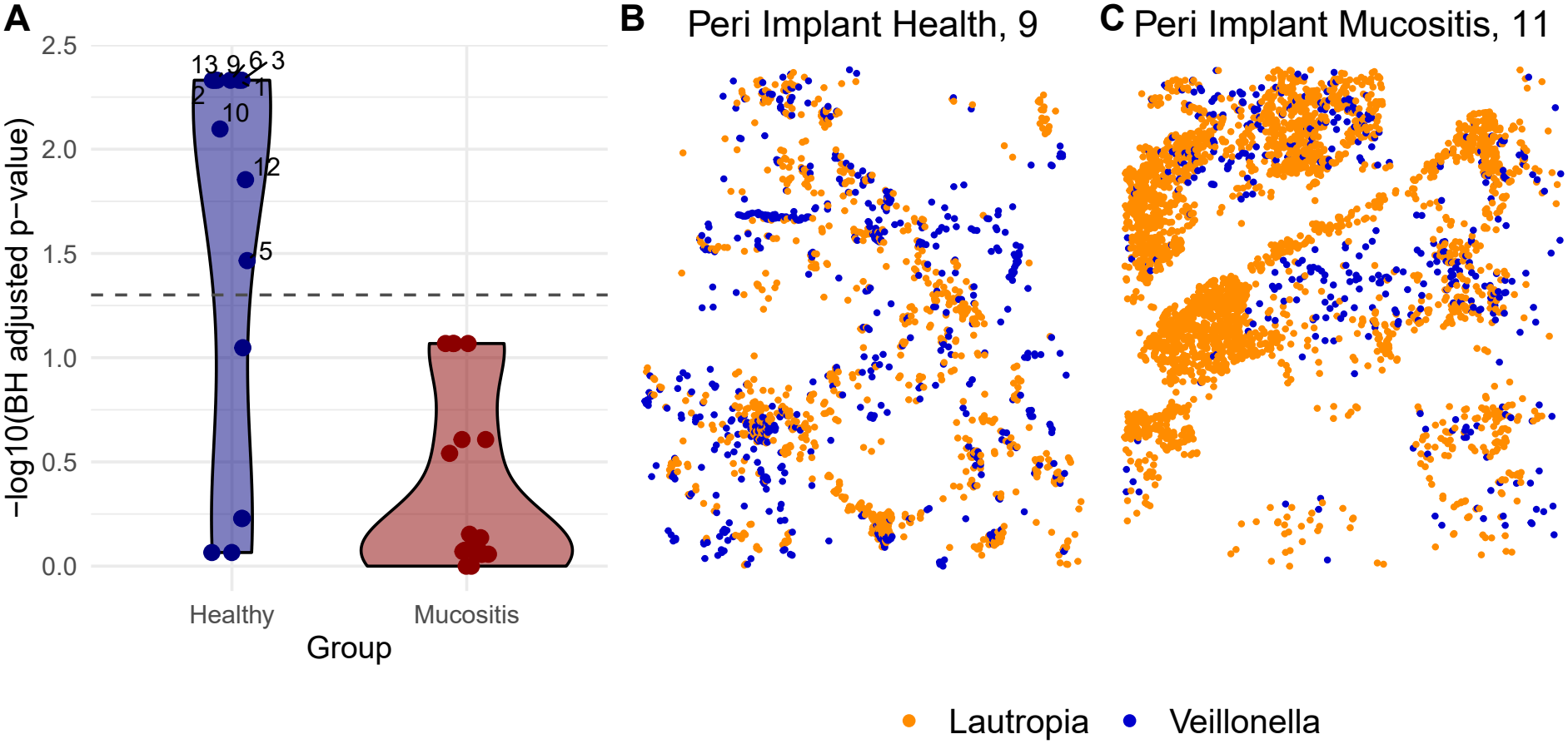
*Post hoc* analysis for dental biofilm data. (A)Distributions of image-level BH-adjusted *p*-values for *Lautropia*–*Veillonella* in healthy and mucositis group (B) Peri implant health, image 9 shows significant co-clustering between *Lautropia*–*Veillonella* (raw image-level *p* = 0.002, within-group BH adjusted *p* = 0.00467). (C) Peri-implant mucositis, image 11 does not show significant co-clustering between *Lautropia*–*Veillonella* (raw image-level *p* = 0.424, within-group BH-adjusted *p* = 0.8056)

Three other pairs showed increased co-clustering in mucositis associated images compared to healthy images: *Actinomyces*–*Gemella* (10/19 vs. 0/14), *Campylobacter*–*Gemella* (11/19 vs. 2/14), and *Campylobacter*–*Veillonella* (12/19 vs. 3/14). These differences were significant in the difference-of-proportions permutation test before adjustment for multiple comparisons, but none remained significant at the 0.1 level after BH adjustment.

These comparisons are exploratory with two caveats. Firstly, the power of `ARShift` depends on the number of cells of each genus in an image, so detection rates can be affected by abundance. However, in this dataset, the total number of cells corresponding to each genus did not differ between groups (all *p*-values comparing log counts using t-test *>* 0.05), thus the results can not be fully driven by the total abundance level. Secondly, this *post hoc* approach reduces each image to a binary indicator of whether co-clustering was detected, which discards information on the strength of the association and may limit power.

## 4 Discussion

Imaging-based technologies such as HiPR-FISH and CLASI-FISH [Valm et al., 2011] now facilitate the mapping of the location of individual microbial cells within a biofilm or tissue microenvironment, enabling the study of how microbial spatial organization relates to health and disease. A fundamental question in such data is whether two taxa co-cluster, that is, whether their cells appear near each other more often than expected by chance. However, valid and powerful tests for this question are lacking. Commonly used permutation tests based on random labeling ignore the fact that each taxon forms its own colonies, and existing random shift tests are either undefined or underpowered for the irregularly shaped windows typical of imaging samples.

`ARShift` addresses both of these limitations. Like other random shift tests, it preserves the clustering of each taxon without requiring a parametric model. Unlike them, it accounts for the smaller overlap windows created by shifting. Each centered *K* function is scaled by the square root of its window area, which reduces the leading-order difference in variance between the observed and shifted statistics. The standardized functions are then compared across a range of radii using the global envelope test [Myllymäki et al., 2017]. In simulations, this simple adjustment maintained the type I error near the nominal level and improved power, especially on irregular windows. We used `ARShift` to primarily test the null hypothesis of independence against a co-clustering (one-sided) alternative, but it is equally applicable for tests of segregation or two-sided tests, which are available in our R package.

Some limitations remain. Firstly, `ARShift` is an approximate rather than exact randomization test. The area standardization corrects only the leading-order dependence of the variance on window size. In finite samples, the distribution of the *K* function estimator also depends on the shape of the overlap window, edge effects, and the number of cells it contains. As a result, the observed and shifted standardized functions are only approximately exchangeable. This non - exchangeability is also present in the existing variance-corrected random-shift procedure, VCShift (Mrkvička et al. [2020]).

Secondly, `ARShift`, like all random shift approaches, assumes that the shifted point process is stationary, that is, its distribution is unchanged by translation. Stationarity is stronger than homogeneity, as it also requires the same clustering structure throughout the window. This is a standard assumption in spatial point pattern analysis and is reasonable for our biofilm images, whose observation windows were restricted to the region occupied by the biofilm. However, stationarity cannot be fully verified from a single image, because clustering and spatial inhomogeneity cannot be distinguished from a single realization of a point process [Bartlett, 1964, Gelfand et al., 2010]. When the intensity is expected to vary across the sample, for example because both taxa prefer the same region, researcher needs to decide whether this is the type of “clustering” he/she is interested in. If not, the homogeneous *K* function in `ARShift` may be replaced by the inhomogeneous *K* function [Baddeley et al., 2000]. The two processes are then assumed to be independent given their intensity functions, so that a shared preference for the same region is not counted as co-clustering. For this to work, the processes need to be second-order intensity-reweighted stationary. We leave a careful investigation of this extension to future research.

Finally, `ARShift` is designed to test co-clustering within a single image. In the peri-implant biofilm data, we compared the two clinical groups by combining the image-level `ARShift` results in a *post hoc*, exploratory analysis. This revealed that *Lautropia*–*Veillonella* co-clustered preferentially in healthy biofilms, consistent with the literature on dental biofilms. As this *post hoc* approach reduces each image-level test to a binary summary, it does not use the full information in the test statistics and may have limited power. Methods that formally combine evidence across multiple images, are therefore needed to test differences in co-clustering between groups; this remains an important direction for future work.

## 5 Methods

### Problem setup

Our motivating data come from the HiPR-FISH study of peri-implant biofilms by Grodner et al. [2024], which we use throughout to fix ideas. Each image records the location and genus of every detected bacterial cell in a biofilm fragment. The observation window *W*_0_ is the region occupied by the biofilm, delineated as in Liu et al. [2026], and is typically irregular and non-convex (Figure 2 left panel. For a given pair of genera, say *X* and *Y*, we regard the locations of their cells in *W*_0_ as realizations of two point processes, Φ and Ψ, with *n*_Φ_(*W*_0_) and *n*_Ψ_(*W*_0_) cells, respectively. Within each image, cells of a single genus typically form colonies, so both Φ and Ψ are clustered. The scientific question is whether the two taxa are found near each other more often than these individual clustering patterns alone would produce, i.e., whether *X* and *Y* co-cluster. We formalize this as a test of

*H*_0_ : Φ ╨ Ψ versus *H*_1_ : Φ and Ψ co-cluster, where ╨ denotes independence in the sense of superposition.

### Bivariate Ripley’s K statistics

To quantify the spatial association between taxa *X* and *Y*, we use the bivariate Ripley’s *K* function defined in (1). Given Φ and Ψ observed in *W*_0_, it is estimated at radius *r* by

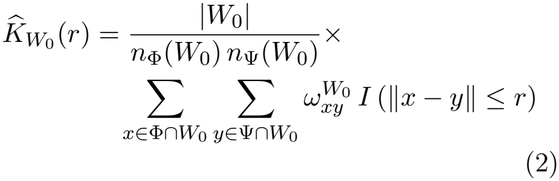

where 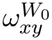 is an edge-correction weight (Hanisch and Stoyan [1979]) that compensates for neighbors of *x* lying outside *W*_0_.

### Area-corrected random shift (ARShift)

`ARShift` constructs a null distribution by translating one taxon relative to the other. The pattern of taxon *X*, Φ, is kept fixed, and the pattern of taxon *Y*, Ψ, is translated by *B* random shift vectors *v*_1_, …, *v*_*B*_. For each shift *v*_*b*_, every cell of Ψ is moved to *y* + *v*_*b*_, and the bivariate *K* function between Φ and the shifted pattern Ψ + *v*_*b*_ is recomputed.

Since the cells of Ψ are observed only within *W*_0_, the shifted pattern is observed only within the translated window *W*_0_ +*v*_*b*_; and both patterns are therefore observed jointly only on the overlap window *W*_*b*_ = *W*_0_ ∩ (*W*_0_ + *v*_*b*_). Let *n*_Φ_(*W*_*b*_) and 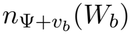 denote the numbers of cells of Φ and of Ψ + *v*_*b*_, respectively, in *W*_*b*_. Since a cell *y* of Ψ lies in *W*_*b*_ after the shift if and only if *y* ∈ *W*_*b*_ − *v*_*b*_, the latter is the number of cells of Ψ in *W*_*b*_ − *v*_*b*_, a subregion of *W*_0_.

We can calculate the bivariate *K* function as in equation 2 with *W*_*b*_ in place of *W*_0_.

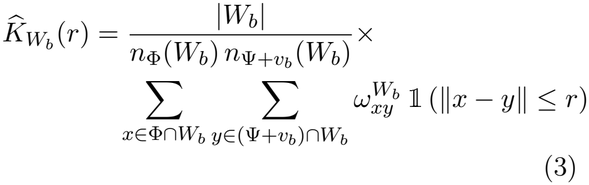

Here 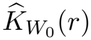 is the observed statistic on the original space, corresponding to *v*_0_ = 0.

In `ARShift`, the observed function 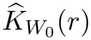 is compared with the shifted functions 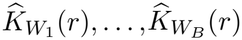. To account for the smaller size of the overlap windows after shift, `ARShift` first standardizes each function according to its expectation and the area of the window on which it is computed.

Specifically, for a given radius *r*, let *θ*(*r*) denote the expected value of the bivariate *K* function estimator under *H*_0_. We estimate *θ*(*r*) by 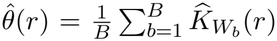, and define the area-standardized statistics as

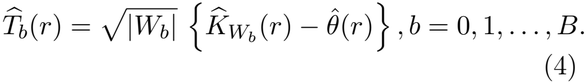

Subsequent inference can be conducted based on comparing the observed statistic 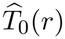 with the shifted statistics 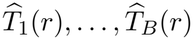, as described in the next section.

#### Rationale

The goal of normalizing the bivariate *K* is to equalize the variance so that they are comparable even when they are computed from different windows. The K-function estimator is a normalized, edge-corrected count of pairs of cells within a specified distance. Although these pair contributions are dependent, under stationarity, sufficiently short-range spatial dependence, and other regularity conditions, a large observation window can be viewed as containing many weakly dependent regions. Thus, the variance decreases on the order of the inverse window area asymptotically.

Specifically, Waagepetersen and Guan [2009] showed that for Brillinger mixing point processes, the variance of the univariate *K* function estimator is of order 1*/*|*W*|. Lemma 1 of Supplementary materials establishes the corresponding variance bound for the Ripley’s bivariate K normalized by the true intensities. Remark 1 expands it to Ripley’s bivariate K with estimated intensities, provided those estimates are uniformly bounded away from zero. This motivates the area scaling in (4). The spatial dependence condition in Lemma 1 requires that the deviation of each taxon’s pair correlation function from one is absolutely integrable. This is the second-order condition in Brillinger mixing and is satisfied by a wide class of point processes including homogeneous Poisson, stationary Thomas, Neyman–Scott, and log-Gaussian Cox Processes.

#### Choice of shift radius

In `ARShift`, we chose each shift vector *v*_*b*_ independently from the uniform distribution on a disc centered at the origin. The radius of this disc is set to the inradius of *W*_0_, that is, the radius of the largest disc that fits inside *W*_0_. NCShift and VCShift use the same shift distribution. This radius allows the relative position of the two taxa to vary over a wide range, while ensuring that each overlap window *W*_*b*_ retains a substantial portion of the data. For rectangular windows, every overlap window retains at least a quarter of the area of *W*_0_ (Proposition 1, Supplementary Materials). Consequently, |*W*_*b*_| → ∞ whenever |*W*_0_| → ∞, and the overlap windows satisfy the same asymptotic conditions as the original window. For irregular windows, we still require the same relative relationship between the original and shifted window sizes, which can be evaluated easily in practice.

### Global envelope test

At a single radius *r*, it is straightforward to compare the observed statistic 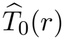 with the shifted statistics 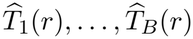 for inference. However, different radii capture association at different spatial scales. Small radii reflect close contact between neighboring cells, whereas larger radii reflect co-clustering at the level of colonies or larger regions.

Since the scale at which two taxa co-cluster is not known in advance, the observed and shifted statistics must be compared over a range of radii. Testing at each radius separately and selecting the most significant *p*-value would inflate the type I error. To avoid this problem, we use the global envelope test [Myllymäki et al., 2017], which assesses the observed curve as a whole and controls type I error overall.

The test proceeds in three steps. First, at each radius *r*_*j*_ ∈ (*r*_1_, …, *r*_*J*_), we rank the *B* + 1 values 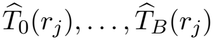, and let 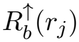 denote the rank of 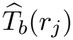, with rank 1 for the smallest value. Second, since large values indicate co-clustering, we assign each function the extreme rank

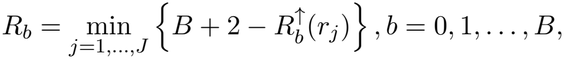

so that *R*_*b*_ = 1 if 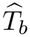 is the largest of all functions at some radius. Thus, a function has a small extreme rank if it is unusually large at at least one radius. Since several functions can share the same extreme rank, we break ties using extreme rank lengths [Myllymäki et al., 2017], i.e., among functions with the same extreme rank, we consider the one that is extreme at more radii to be more extreme. Third, we compute the *p*-value as the proportion of the *B* + 1 functions that are at least as extreme as 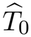 under this ordering.

In practice, we select an evenly spaced grid of radii *r*_1_(= 0) *< r*_2_ *<* … *< r*_*J*_ = *r*_max_, with *J* = 50 and *r*_max_ equal to 0.3 times the inradius of *W*_0_, following the settings of Mrkvička et al. [2020].

The procedure above is a one-sided test for co-clustering. A one-sided test for segregation follows the same steps with the roles of large and small values reversed. For a two-sided alternative, a function is instead considered extreme if it is unusually large or unusually small at one or more radii. Denoting by 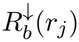 the pointwise descending rank of 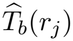, with rank 1 for the largest value, the extreme rank becomes

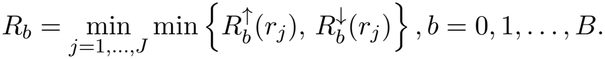

As in the one-sided case, ties are broken by extreme rank lengths, and the *p*-value is the proportion of the *B* + 1 functions that are at least as extreme as 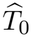.

### Simulation Studies

We conducted simulation studies to evaluate the type I error and power of `ARShift` and to compare it with three existing random shift procedures including NCShift, TorShift, and VCShift.

We generated data from three classes of stationary clustered point processes, chosen to represent different mechanisms of spatial clustering. The parameters of each scenario are given in Table 2, and an example realization from each scenario is shown in Figure S1.

**Table 2:** Data-generating scenarios for the simulation studies. For the Thomas process (Gaussian cluster kernel) and the Neyman–Scott process (Cauchy cluster kernel), *κ* is the intensity of parent points, *μ* is the mean number of offspring per parent, so that the expected number of cells per unit area is *κμ*, and *σ* is the scale of the cluster kernel. For the log-Gaussian Cox process, *μ* and *σ*^2^ are the mean and variance of the underlying Gaussian random field, and *s* is the scale of its Gaussian covariance function. Subscripts Φ and Ψ indicate the values used for each taxon. In the null scenarios, Φ and Ψ are generated independently with these parameters; in the corresponding power scenarios (P1–P9), Φ is generated as shown and Ψ is obtained by displacing each point of Φ uniformly within a disc of radius 0.2. Example realizations are shown in Figure S1.

| **Scenario** | **Scale** | **Scale parameters** |
|---|---|---|
| *Thomas process* |  |  |
| *κ*<sub>Φ</sub> = 12, *κ*<sub>Ψ</sub> = 10; *μ*<sub>Φ</sub> = 30, *μ*<sub>Ψ</sub> = 20 |  |  |
| S1 | Small | *σ*<sub>Φ</sub> = 0.02, *σ*<sub>Ψ</sub> = 0.01 |
| S2 | Medium | *σ*<sub>Φ</sub> = 0.05, *σ*<sub>Ψ</sub> = 0.04 |
| S3 | Large | *σ*<sub>Φ</sub> = 0.15, *σ*<sub>Ψ</sub> = 0.10 |
| *Log-Gaussian Cox process (Gaussian covariance)* |  |  |
| *μ*<sub>Φ</sub> = *μ*<sub>Ψ</sub> = 4.5; *σ*<sup>2</sup> = 1 |  |  |
| S4 | Small | *s* = 0.1 |
| S5 | Medium | *s* = 0.3 |
| S6 | Large | *s* = 0.5 |
| *Neyman–Scott process (Cauchy kernel)* |  |  |
| *κ*<sub>Φ</sub> = 20, *κ*<sub>Ψ</sub> = 15; *μ*<sub>Φ</sub> = 30, *μ*<sub>Ψ</sub> = 20 |  |  |
| S7 | Small | *σ*<sub>Φ</sub> = 0.02, *σ*<sub>Ψ</sub> = 0.01 |
| S8 | Medium | *σ*<sub>Φ</sub> = 0.05, *σ*<sub>Ψ</sub> = 0.04 |
| S9 | Large | *σ*<sub>Φ</sub> = 0.15, *σ*<sub>Ψ</sub> = 0.10 |

1. **Thomas process**. Parent points follow a homogeneous Poisson process with intensity *κ*; each parent produces a Poisson number of offsprings with mean *μ*, displaced from the parent according to an isotropic bivariate normal distribution with standard deviation *σ*. The resulting cell intensity is *κμ*. This process produces compact, well-separated clusters, resembling colonies that grow from founder cells.
2. **Log-Gaussian Cox process (LGCP)**. The underlying log intensity is modeled by *Z*(*u*) — a Gaussian random field with mean *μ*, variance *σ*^2^ and isotropic covariance function *C*(*r*) = *σ*^2^ exp(—(*r/s*)^2^). Conditional on this observed intensity *λ*(*u*) = exp {*Z*(*u*)}, points follow an inhomogeneous Poisson process. Larger values of *s* indicate more dispersed clusters. A stationary LGCP is intended to mimic spatial variations that are random around a shared baseline, potentially reflecting localized random fluctuations in the microbial environment. This results in patches of irregular size and shape, as might result from local nutrient or oxygen gradients.
3. **Neyman–Scott process with a Cauchy kernel**. The parent–offspring mechanism is the same as in Thomas process, with parent intensity *κ* and mean number of offspring *μ*, but offspring displacements follow a heavy-tailed Cauchy-type kernel with scale *σ*. Each cluster has a dense core and a diffuse halo, and spatial dependence extends over longer distances, mimicking colonies whose cells disperse beyond a compact core.

In Table 2, the subscripts Φ and Ψ indicate the parameter values used for each taxon.

All three classes satisfy the Brillinger mixing condition underlying `ARShift`. For each class, we considered three cluster scales, giving nine null scenarios (S1–S9; Table 2), in which Φ and Ψ were generated independently and superimposed. In the corresponding alternative scenarios (P1–P9), Φ was generated as in the null scenario, and Ψ was created by adding independent randomly generated jitters (from the uniform disc with radius 0.2) to the points of Φ. As a result, every cell of Ψ lies near a cell of Φ, so the two taxa co-cluster, and Ψ follows the clustering pattern of Φ.

Each scenario was simulated on two observation windows, a unit square [0, 1]^2^, and an irregular window obtained by down-scaling the observation window of an image from a peri-implant mucositis sample (represented in the left panel of Figure 2). On the irregular window, the original statistic as well as toroidal shift was applied on the bounding rectangle of the window, so that wrapped points could fall outside the sample region.

We also simulated scenarios in which the point processes are more sparse or more dense. Details are provided in sections S3 and S4 of the Supplement (Tables S1, S2, S3, S4, Figures S2, S3). For Thomas Process and Neyman Scott, the sparse/dense simulated data has lower/higher parent point intensity as well as lower/higher average number of offspring for each parent. For Log Gaussian Cox Process the sparse and dense data differ only with respect to mean intensities (2 versus 6) of the Gaussian random field.

For all methods, we used the bivariate *K* function with isotropic edge correction, evaluated at *J* = 50 evenly spaced radii up to 0.3 times the inradius of the window, with *B* = 499 random shifts and the one-sided global envelope test with extreme rank length ordering at *α* = 0.05. For `ARShift`, NCShift, and VCShift, shift vectors were generated uniformly from a disc with radius equal to the inradius of the window. For each scenario and window, we generated 1,000 datasets and recorded the rejection rate of each method. Under the null scenarios, rates outside the 95% Monte Carlo interval (0.036, 0.064) were classified as conservative or inflated; under the alternative scenarios, the rejection rate estimates the power.

## 6 Data Availability

The R package implementing the method and code to replicate all simulations in this manuscript is available on GitHub (https://github.com/asmita112358/spatbiome) and CRAN (https://CRAN.R-project.org/package=spatbiome). The processed dental biofilm data are available at https://doi.org/10.5281/zenodo.24094726. The R code to construct observation windows for biofilm samples is available at https://github.com/liuruoqian/MiSA.

## 7. Acknowledgments

This work was supported in part by the National Institutes of Health under grants R01GM147162 (Zhao, Roy, Deng), R01GM155734 (Ling, Zhao), R37AI189855, R01AI176681 and P01AI102851.

