## Supplementary Materials for "ARShift: A Nonparametric Test for Taxon Co-clustering in Spatial Microbiome Data"

[1]Department of Biostatistics, Johns Hopkins University
[2]Population Health Sciences, Weill Cornell Medicine
[3]School of Oceanography, University of Washington
[4]Department of Epidemiology and Biostatistics, Memorial Sloan Kettering Cancer Center
[5]Department of Biostatistics, University of North Carolina at Chapel Hill
[6]Nancy E and Peter C Meinig School of Biomedical Engineering, Cornell University
[*]Corresponding author: nzhao10@jhu.edu


#### S1 Example datasets from the main simulations

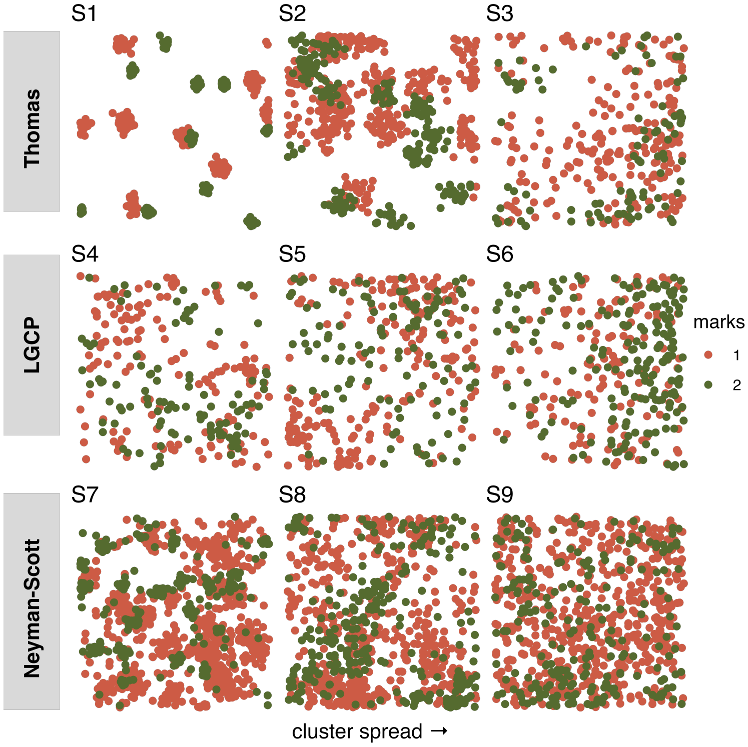



Figure S1: Example datasets from scenarios S1–S9 on the rectangular window. Parameters for each scenario are given in Table 2 of the main manuscript.

### S2 Theoretical results

We first state the general assumptions.

**Assumption 1.** *$\Phi$ and $\Psi$ are stationary point processes on $\mathbb{R}^2$ with constant intensities $\lambda_\Phi$ and $\lambda_\Psi$, respectively, where $0 < C_0 < \lambda_\Phi, \lambda_\Psi < \infty$.*

**Assumption 2.** *The pair correlation functions of $\Phi$ and $\Psi$, denoted by $g_\Phi$ and $g_\Psi$, satisfy*

$$
\begin{aligned}
g_\Phi^{(2)}(x_1, x_2) &= g_\Phi(x_1 - x_2), \\
g_\Psi^{(2)}(y_1, y_2) &= g_\Psi(y_1 - y_2),
\end{aligned}
$$

*with*

$$
\int_{\mathbb{R}^2} |g_\Phi(h) - 1| \, dh < K_1 < \infty, \qquad \int_{\mathbb{R}^2} |g_\Psi(h) - 1| \, dh < K_1 < \infty.
$$

**Assumption 3.** *Under $H_0$, $\Phi$ and $\Psi$ are independent.*

**Lemma 1.** *Consider two independent, stationary point processes $\Phi$ and $\Psi$ on $\mathbb{R}^2$ with constant intensities $\lambda_\Phi, \lambda_\Psi \in (0, \infty)$ and second-order product densities $\lambda_\Phi^{(2)}$ and $\lambda_\Psi^{(2)}$. Suppose Assumptions 1–3 hold. For fixed $r$, the variance of the bivariate $K$-function estimator between $\Phi$ and $\Psi$ is $O(1/|W|)$ as $|W| \to \infty$.*

*Proof.* Define

$$
f_r(x, y) = \frac{w(x, y) \, \mathbb{1}(\|x - y\| \leq r)}{|W| \lambda_\Phi \lambda_\Psi},
$$

And

$$
K_W = \sum_{x \in \Phi \cap W} \sum_{y \in \Psi \cap W} f_r(x, y)
$$

where $w(x, y)$ is any bounded edge-correction weight and $\lambda_\Psi, \lambda_\Psi$ are constant intensities by Assumption 1. By Assumption 3 and the Campbell theorem,

$$
\operatorname{Var}\left( \sum_{x \in \Phi \cap W} \sum_{y \in \Psi \cap W} f_r(x, y) \right) = I + II + III + IV,
$$

where

$$
\begin{aligned}
I &:= \int_W \int_W f_r(x, y)^2 \lambda_\Phi \lambda_\Psi \, dx \, dy, \\
II &:= \int_W \int_W \int_W f_r(x, y) f_r(u, y) \lambda_\Phi^{(2)}(x, u) \lambda_\Psi \, dx \, du \, dy, \\
III &:= \int_W \int_W \int_W f_r(x, y) f_r(x, v) \lambda_\Phi \lambda_\Psi^{(2)}(y, v) \, dx \, dy \, dv, \\
IV &:= \int_{W^4} f_r(x, y) f_r(u, v) \left\{ \lambda_\Phi^{(2)}(x, u) \lambda_\Psi^{(2)}(y, v) - \lambda_\Phi^2 \lambda_\Psi^2 \right\} \, dx \, dy \, du \, dv.
\end{aligned}
$$

By stationarity,

$$
\lambda_\Phi^{(2)}(x, u) = \lambda_\Phi^2 g_\Phi(x - u), \qquad \lambda_\Psi^{(2)}(y, v) = \lambda_\Psi^2 g_\Psi(y - v).
$$

**Term I.** Since $\lambda_\Phi$, $\lambda_\Psi$, and $w$ are bounded, for a constant $C < \infty$,

$$
\begin{aligned}
I &\leq \frac{C}{|W|^2} \int_W \int_W \mathbb{1}(\|x - y\| \leq r)\, dx\, dy \\
&= \frac{C}{|W|^2} \int_W |B(y, r) \cap W|\, dy \\
&\leq \frac{C}{|W|^2} \int_W |B(y, r)|\, dy \\
&= \frac{C}{|W|} \pi r^2 = O\left(\frac{1}{|W|}\right).
\end{aligned}
$$

**Terms II** and **III** can be shown to be $O(1/|W|)$ using similar arguments.

**Term IV.**

$$
|IV| \leq \frac{C}{|W|^2} \int_{W^4} \mathbb{1}(\|x - y\| \leq r) \mathbb{1}(\|u - v\| \leq r) \left| g_\Phi(x - u) g_\Psi(y - v) - 1 \right|\, dx\, dy\, du\, dv.
$$

Write $y = x + h$ and $v = u + k$. Since $y \in B(x, r)$ and $v \in B(u, r)$, we have $\|h\|, \|k\| \leq r$, and hence $\|h - k\| \leq 2r$. Then

$$
|IV| \leq \frac{C}{|W|^2} \int_W \int_W \int_{B(0,r)} \int_{B(0,r)} \left| g_\Phi(x - u) g_\Psi(x - u + h - k) - 1 \right|\, dk\, dh\, du\, dx.
$$

Let $m = x - u$. For fixed $x$, $u = x - m$ and $du = dm$. Since $u \in W$, the condition becomes $x - m \in W$, or equivalently $x \in W \cap (W + m)$. Hence

$$
\begin{aligned}
|IV| &\leq \frac{C}{|W|^2} \int_{\mathbb{R}^2} |W \cap (W + m)| \int_{B(0,r)} \int_{B(0,r)} \left| g_\Phi(m) g_\Psi(m + h - k) - 1 \right|\, dk\, dh\, dm \\
&\leq \frac{C}{|W|} \int_{B(0,r)} \int_{B(0,r)} \int_{\mathbb{R}^2} \left| g_\Phi(m) g_\Psi(m + h - k) - 1 \right|\, dm\, dk\, dh
\end{aligned}
$$

To bound this last integral, expand

$$
g_\Phi(m) g_\Psi(m + h - k) - 1 = [g_\Phi(m) - 1] + [g_\Psi(m + h - k) - 1] + [g_\Phi(m) - 1][g_\Psi(m + h - k) - 1].
$$

By the triangle inequality,

$$
|IV| \leq \frac{C}{|W|} (J_1 + J_2 + J_3),
$$

where

$$
\begin{aligned}
J_1 &:= \int_{B(0,r)} \int_{B(0,r)} \int_{\mathbb{R}^2} |g_\Phi(m) - 1|\, dm\, dk\, dh, \\
J_2 &:= \int_{B(0,r)} \int_{B(0,r)} \int_{\mathbb{R}^2} |g_\Psi(m + h - k) - 1|\, dm\, dk\, dh, \\
J_3 &:= \int_{B(0,r)} \int_{B(0,r)} \int_{\mathbb{R}^2} |g_\Phi(m) - 1|\, |g_\Psi(m + h - k) - 1|\, dm\, dk\, dh.
\end{aligned}
$$

By Assumption 2,

$$
\begin{aligned}
J_1 &= (\pi r^2)^2 \int_{\mathbb{R}^2} |g_\Phi(m) - 1|\, dm \leq (\pi r^2)^2 K_1, \\
J_2 &= \int_{B(0,r)} \int_{B(0,r)} \left( \int_{\mathbb{R}^2} |g_\Psi(z) - 1|\, dz \right) dk\, dh \\
&= (\pi r^2)^2 \int_{\mathbb{R}^2} |g_\Psi(z) - 1|\, dz \leq (\pi r^2)^2 K_1.
\end{aligned}
$$

For $J_3$, Tonelli's theorem and the substitution $z = m + h - k$ give

$$
\begin{aligned}
J_3 &= \int_{B(0,r)} \int_{\mathbb{R}^2} |g_\Phi(m) - 1| \left( \int_{B(0,r)} |g_\Psi(m + h - k) - 1| \, dk \right) dm \, dh \\
&= \int_{B(0,r)} \int_{\mathbb{R}^2} |g_\Phi(m) - 1| \left( \int_{B(m+h,r)} |g_\Psi(z) - 1| \, dz \right) dm \, dh \\
&\leq \int_{B(0,r)} \int_{\mathbb{R}^2} |g_\Phi(m) - 1| \left( \int_{\mathbb{R}^2} |g_\Psi(z) - 1| \, dz \right) dm \, dh \\
&= \pi r^2 \left( \int_{\mathbb{R}^2} |g_\Phi(m) - 1| \, dm \right) \left( \int_{\mathbb{R}^2} |g_\Psi(z) - 1| \, dz \right) \\
&\leq \pi r^2 K_1^2.
\end{aligned}
$$

As a result,

$$
|IV| \leq \frac{C}{|W|} \left[ 2(\pi r^2)^2 K_1 + \pi r^2 K_1^2 \right] = O\left(|W|^{-1}\right).
$$

$\square$

**Remark 1.** *Lemma 1 also holds for the bivariate-$K$ estimator with estimated intensities if there exists a fixed constant $0 < C_0 < \min\{\lambda_\Phi, \lambda_\Psi\}$, independent of $W$, such that $\widehat{\lambda}_\Phi, \widehat{\lambda}_\Psi \geq C_0$ almost surely. Equivalently, $n_\Phi(W) \geq C_0|W|$ and $n_\Psi(W) \geq C_0|W|$ almost surely. Define*

$$
\widehat{f}_r(x, y) = \frac{w(x, y) \, \mathbb{1}(\|x - y\| \leq r)}{|W| \widehat{\lambda}_\Phi \widehat{\lambda}_\Psi}, \qquad \widehat{K}_W = \sum_{x \in \Phi \cap W} \sum_{y \in \Psi \cap W} \widehat{f}_r(x, y),
$$

*where*

$$
\widehat{\lambda}_\Phi = \frac{n_\Phi(W)}{|W|}, \qquad \widehat{\lambda}_\Psi = \frac{n_\Psi(W)}{|W|}
$$

*Then $\widehat{K}_W = R_W K_W$, where $R_W = \frac{\lambda_\Phi \lambda_\Psi}{\widehat{\lambda}_\Phi \widehat{\lambda}_\Psi}$. By the count variance formula and Assumption 2,*

$$
\begin{aligned}
\mathrm{Var}(n_\Phi(W)) &= \lambda_\Phi |W| + \lambda_\Phi^2 \int_{W^2} \left[ g_\Phi(x - y) - 1 \right] dx \, dy \\
&\leq \lambda_\Phi |W| + \lambda_\Phi^2 \int_{W^2} |g_\Phi(x - y) - 1| \, dx \, dy \\
&\leq (\lambda_\Phi + \lambda_\Phi^2 K_1)|W|.
\end{aligned}
$$

*Similarly,*

$$
\mathrm{Var}(n_\Psi(W)) \leq (\lambda_\Psi + \lambda_\Psi^2 K_1)|W|
$$

*i.e,*

$$
\mathbb{E}\left( \widehat{\lambda}_\Phi - \lambda_\Phi \right)^2 \leq \frac{\lambda_\Phi + \lambda_\Phi^2 K_1}{|W|}, \qquad \mathbb{E}\left( \widehat{\lambda}_\Psi - \lambda_\Psi \right)^2 \leq \frac{\lambda_\Psi + \lambda_\Psi^2 K_1}{|W|}.
$$

*We next show that $f(s, t) = 1/(st)$ for $(s, t) \in [C_0, \infty)^2$ is bounded and Lipschitz.*
*Since $s, t \geq C_0, f(s, t) \leq \frac{1}{C_0^2}$. Hence, $f(s, t)$ is bounded. Consequently, $\|R_W\|_\infty \leq \lambda_\Phi \lambda_\Psi / C_0^2$, uniformly in $W$.*

$$
\begin{aligned}
|f(s, t) - f(s', t')| &\leq \frac{1}{t} \left| \frac{1}{s} - \frac{1}{s'} \right| + \frac{1}{s'} \left| \frac{1}{t} - \frac{1}{t'} \right| \quad \textit{(Triangle inequality)} \\
&\leq \frac{|s - s'| + |t - t'|}{C_0^3}.
\end{aligned}
$$

*Since $R_W = \lambda_\Phi \lambda_\Psi f(\widehat{\lambda}_\Phi, \widehat{\lambda}_\Psi)$ and $1 = \lambda_\Phi \lambda_\Psi f(\lambda_\Phi, \lambda_\Psi)$, this bound and $(a+b)^2 \leq 2a^2 + 2b^2$ give*

$$\mathbb{E}[(R_W - 1)^2] \leq \frac{2(\lambda_\Phi \lambda_\Psi)^2}{C_0^6} \left\{ \mathbb{E}[(\widehat{\lambda}_\Phi - \lambda_\Phi)^2] + \mathbb{E}[(\widehat{\lambda}_\Psi - \lambda_\Psi)^2] \right\} = O(|W|^{-1}),$$

*With $\mu_W = \mathbb{E}K_W = O(1)$ by Campbell's theorem,*

$$\begin{aligned}
\operatorname{Var}(\widehat{K}_W) &\leq \mathbb{E}(\widehat{K}_W - \mu_W)^2 \\
&= \mathbb{E}\Big[\big\{R_W(K_W - \mu_W) + (R_W - 1)\mu_W\big\}^2\Big] \\
&\leq 2\|R_W\|_\infty^2 \operatorname{Var}(K_W) + 2\mu_W^2 \mathbb{E}[(R_W - 1)^2] = O(|W|^{-1}),
\end{aligned}$$

*where the last step is by Lemma 1.*

**Proposition 1.** *Consider a rectangular window $W = [0, b] \times [0, a]$ where, without loss of generality, $a \leq b$. Let $v$ be a random shift vector drawn uniformly from a disc centered at $(0, 0)$ with radius equal to the inradius of $W$, and let $W_v = W \cap (W + v)$. Define $\delta_W$ as the diameter of the largest disc contained in $W$. Then*

*(i)* $|W_v| \geq \frac{1}{4}|W|$*;*

*(ii)* $\delta_{W_v} \geq \frac{1}{2}\delta_W$*.*

*Proof.* Let $R_W$ denote the inradius of $W$, so that $R_W = a/2$ and $\delta_W = a$. The smallest overlap windows arise from shift vectors on the boundary of the disc, $v = (R_W \cos\theta, R_W \sin\theta)$ for some $\theta \in [0, 2\pi)$. We show the result for $\theta \in [0, \pi/2]$; the other three quadrants follow by the same argument. Then

$$\begin{aligned}
|W_v| &= (b - R_W \cos\theta)(a - R_W \sin\theta) \\
&= \left(b - \tfrac{a}{2}\cos\theta\right)\left(a - \tfrac{a}{2}\sin\theta\right) \\
&\geq \left(b - \tfrac{b}{2}\cos\theta\right)\left(a - \tfrac{a}{2}\sin\theta\right) \\
&\geq \frac{b}{2} \cdot \frac{a}{2} = \frac{1}{4}|W|.
\end{aligned}$$

Similarly,

$$\delta_{W_v} = \min\left(a - R_W \sin\theta,\ b - R_W \cos\theta\right) \geq \min\left(\frac{a}{2}, \frac{b}{2}\right) = \frac{a}{2} = \frac{1}{2}\delta_W.$$

$\square$

### S3 Simulations: Sparse data

| **Scenario** | **Scale** | **Scale parameters** |
| --- | --- | --- |
| *Thomas process* | | |
| $\kappa_\Phi = 6$, $\kappa_\Psi = 5$; $\mu_\Phi = 20$, $\mu_\Psi = 15$ | | |
| S1 | Small | $\sigma_\Phi = 0.02$, $\sigma_\Psi = 0.01$ |
| S2 | Medium | $\sigma_\Phi = 0.05$, $\sigma_\Psi = 0.04$ |
| S3 | Large | $\sigma_\Phi = 0.15$, $\sigma_\Psi = 0.10$ |
| *Log-Gaussian Cox process (Gaussian covariance)* | | |
| $\mu_\Phi = \mu_\Psi = 2$; $\sigma^2 = 1$ | | |
| S4 | Small | $s = 0.1$ |
| S5 | Medium | $s = 0.3$ |
| S6 | Large | $s = 0.5$ |
| *Neyman–Scott process (Cauchy kernel)* | | |
| $\kappa_\Phi = 10$, $\kappa_\Psi = 7$; $\mu_\Phi = 20$, $\mu_\Psi = 15$ | | |
| S7 | Small | $\sigma_\Phi = 0.02$, $\sigma_\Psi = 0.01$ |
| S8 | Medium | $\sigma_\Phi = 0.05$, $\sigma_\Psi = 0.04$ |
| S9 | Large | $\sigma_\Phi = 0.15$, $\sigma_\Psi = 0.10$ |

Table S1: **Data-generating scenarios for the sparse simulation studies.** For the Thomas process (Gaussian cluster kernel) and the Neyman–Scott process (Cauchy cluster kernel), $\kappa$ is the intensity of parent points, $\mu$ is the mean number of offspring per parent, so that the expected number of cells per unit area is $\kappa\mu$, and $\sigma$ is the scale of the cluster kernel. For the log-Gaussian Cox process, $\mu$ and $\sigma^2$ are the mean and variance of the underlying Gaussian random field, and $s$ is the scale of its Gaussian covariance function. Subscripts $\Phi$ and $\Psi$ indicate the values used for each taxon. In the null scenarios, $\Phi$ and $\Psi$ are generated independently with these parameters; in the corresponding power scenarios (P1–P9), $\Phi$ is generated as shown and $\Psi$ is obtained by displacing each point of $\Phi$ uniformly within a disc of radius 0.2.

| | **Square window** | | | | **Irregular window** | | | |
| --- | --- | --- | --- | --- | --- | --- | --- | --- |
| **Scenario** | AR | NC | VC | Tor | AR | NC | VC | Tor |
| *Thomas process: compact clusters with Gaussian dispersal around Poisson parents* | | | | | | | | |
| S1 (small) | 0.049 | 0.021 ↓ | 0.043 | 0.047 | 0.040 | 0.032 ↓ | 0.037 | 0.063 |
| S2 (medium) | 0.040 | 0.013 ↓ | 0.028 ↓ | 0.059 | 0.037 | 0.016 ↓ | 0.027 ↓ | 0.064 ↑ |
| S3 (large) | 0.029 ↓ | 0.014 ↓ | 0.019 ↓ | 0.059 | 0.025 ↓ | 0.009 ↓ | 0.014 ↓ | 0.106 ↑ |
| *Log-Gaussian Cox process: clustering driven by a heterogeneous random environment* | | | | | | | | |
| S4 (small) | 0.044 | 0.013 ↓ | 0.028 ↓ | 0.048 | 0.034 ↓ | 0.010 ↓ | 0.025 ↓ | 0.109 ↑ |
| S5 (medium) | 0.032 ↓ | 0.009 ↓ | 0.018 ↓ | 0.060 | 0.027 ↓ | 0.010 ↓ | 0.020 ↓ | 0.086 ↑ |
| S6 (large) | 0.031 ↓ | 0.011 ↓ | 0.023 ↓ | 0.057 | 0.020 ↓ | 0.006 ↓ | 0.015 ↓ | 0.101 ↑ |
| *Neyman–Scott process with Cauchy kernel: clusters with heavy-tailed dispersal and diffuse halos* | | | | | | | | |
| S7 (small) | 0.036 ↓ | 0.017 ↓ | 0.037 | 0.055 | 0.041 | 0.018 ↓ | 0.035 ↓ | 0.067 ↑ |
| S8 (medium) | 0.034 ↓ | 0.005 ↓ | 0.022 ↓ | 0.049 | 0.024 ↓ | 0.009 ↓ | 0.019 ↓ | 0.093 ↑ |
| S9 (large) | 0.040 | 0.010 ↓ | 0.022 ↓ | 0.055 | 0.035 ↓ | 0.011 ↓ | 0.024 ↓ | 0.251 ↑ |

Table S2: **Empirical type I error for null scenarios in sparse point processes**. AR, NC, VC, and Tor denote `ARShift`, NCShift, VCShift, and TorShift, respectively. Each row corresponds to one data-generating scenario (Table S1), with cluster scale increasing from small to large within each process. Results are shown for the unit square and for an irregular window derived from a peri-implant mucositis image. Each scenario used 1,000 simulation repetitions, with $B = 499$ random shifts per test and nominal level $\alpha = 0.05$. The 95% Monte Carlo interval for a test of exact size is $[0.0364, 0.0635]$. Red upward arrows mark rates above the interval and blue downward arrows mark rates below it. Classification uses the unrounded rates, with exact boundary values unmarked.

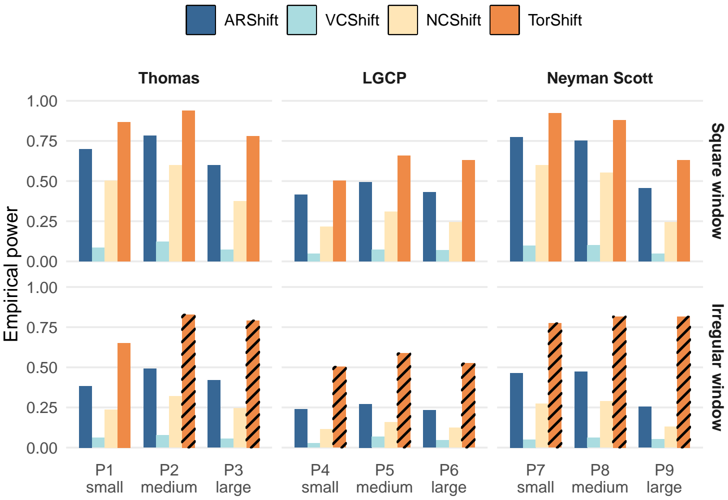


Figure S2: **Empirical power for the alternative scenarios in sparse point processes.** Empirical power for the alternative scenarios. Each rejection rate is based on 1,000 simulated datasets, with 499 random shifts per test. Patterned bars indicate power for methods that had inflated type I error in the corresponding null scenario. Because these tests are not valid in that setting, their power is not comparable to that of the other methods.

### S4 Simulations: Dense data

| Scenario | Scale | Scale parameters |
| --- | --- | --- |
| *Thomas process* | | |
| $\kappa_\Phi = 20$, $\kappa_\Psi = 15$; $\mu_\Phi = 40$, $\mu_\Psi = 30$ | | |
| S1 | Small | $\sigma_\Phi = 0.02$, $\sigma_\Psi = 0.01$ |
| S2 | Medium | $\sigma_\Phi = 0.05$, $\sigma_\Psi = 0.04$ |
| S3 | Large | $\sigma_\Phi = 0.15$, $\sigma_\Psi = 0.10$ |
| *Log-Gaussian Cox process (Gaussian covariance)* | | |
| $\mu_\Phi = \mu_\Psi = 6$; $\sigma^2 = 1$ | | |
| S4 | Small | $s = 0.1$ |
| S5 | Medium | $s = 0.3$ |
| S6 | Large | $s = 0.5$ |
| *Neyman–Scott process (Cauchy kernel)* | | |
| $\kappa_\Phi = 25$, $\kappa_\Psi = 20$; $\mu_\Phi = 40$, $\mu_\Psi = 30$ | | |
| S7 | Small | $\sigma_\Phi = 0.02$, $\sigma_\Psi = 0.01$ |
| S8 | Medium | $\sigma_\Phi = 0.05$, $\sigma_\Psi = 0.04$ |
| S9 | Large | $\sigma_\Phi = 0.15$, $\sigma_\Psi = 0.10$ |

Table S3: **Data-generating scenarios for the dense simulation studies**. For the Thomas process (Gaussian cluster kernel) and the Neyman–Scott process (Cauchy cluster kernel), $\kappa$ is the intensity of parent points, $\mu$ is the mean number of offspring per parent, so that the expected number of cells per unit area is $\kappa\mu$, and $\sigma$ is the scale of the cluster kernel. For the log-Gaussian Cox process, $\mu$ and $\sigma^2$ are the mean and variance of the underlying Gaussian random field, and $s$ is the scale of its Gaussian covariance function. Subscripts $\Phi$ and $\Psi$ indicate the values used for each taxon. In the null scenarios, $\Phi$ and $\Psi$ are generated independently with these parameters; in the corresponding power scenarios (P1–P9), $\Phi$ is generated as shown and $\Psi$ is obtained by displacing each point of $\Phi$ uniformly within a disc of radius 0.2.

| | **Square window** | | | | **Irregular window** | | | |
|---|---|---|---|---|---|---|---|---|
| **Scenario** | AR | NC | VC | Tor | AR | NC | VC | Tor |
| *Thomas process: compact clusters with Gaussian dispersal around Poisson parents* | | | | | | | | |
| S1 (small) | 0.030 ↓ | 0.010 ↓ | 0.024 ↓ | 0.047 | 0.041 | 0.016 ↓ | 0.036 ↓ | 0.111 ↑ |
| S2 (medium) | 0.040 | 0.013 ↓ | 0.023 ↓ | 0.055 | 0.049 | 0.022 ↓ | 0.027 ↓ | 0.127 ↑ |
| S3 (large) | 0.051 | 0.010 ↓ | 0.025 ↓ | 0.075 ↑ | 0.048 | 0.017 ↓ | 0.030 ↓ | 0.449 ↑ |
| *Log-Gaussian Cox process: clustering driven by a heterogeneous random environment* | | | | | | | | |
| S4 (small) | 0.055 | 0.026 ↓ | 0.030 ↓ | 0.052 | 0.058 | 0.020 ↓ | 0.033 ↓ | 0.193 ↑ |
| S5 (medium) | 0.049 | 0.024 ↓ | 0.026 ↓ | 0.076 ↑ | 0.035 ↓ | 0.013 ↓ | 0.027 ↓ | 0.155 ↑ |
| S6 (large) | 0.041 | 0.017 ↓ | 0.027 ↓ | 0.105 ↑ | 0.038 | 0.020 ↓ | 0.024 ↓ | 0.274 ↑ |
| *Neyman–Scott process with Cauchy kernel: clusters with heavy-tailed dispersal and diffuse halos* | | | | | | | | |
| S7 (small) | 0.048 | 0.013 ↓ | 0.026 ↓ | 0.051 | 0.044 | 0.017 ↓ | 0.026 ↓ | 0.133 ↑ |
| S8 (medium) | 0.047 | 0.014 ↓ | 0.021 ↓ | 0.049 | 0.035 ↓ | 0.015 ↓ | 0.023 ↓ | 0.281 ↑ |
| S9 (large) | 0.043 | 0.005 ↓ | 0.023 ↓ | 0.061 | 0.028 ↓ | 0.010 ↓ | 0.024 ↓ | 0.869 ↑ |

Table S4: **Empirical type I error for null scenarios in dense point processes**. AR, NC, VC, and Tor denote `ARShift`, NCShift, VCShift, and TorShift, respectively. Each row corresponds to one data-generating scenario (Table S3), with cluster scale increasing from small to large within each process. Results are shown for the unit square and for an irregular window derived from a peri-implant mucositis image. Each scenario used 1,000 simulation repetitions, with $B = 499$ random shifts per test and nominal level $\alpha = 0.05$. The 95% Monte Carlo interval for a test of exact size is $[0.0364, 0.0635]$. Red upward arrows mark rates above the interval and blue downward arrows mark rates below it. Classification uses the unrounded rates, with exact boundary values unmarked.

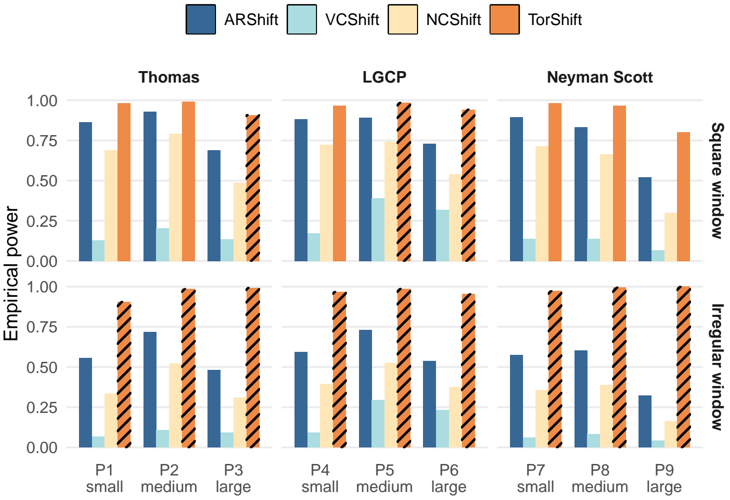


Figure S3: **Empirical power for the alternative scenarios in dense point processes.** Empirical power for the alternative scenarios. Each rejection rate is based on 1,000 simulated datasets, with 499 random shifts per test. Patterned bars indicate power for methods that had inflated type I error in the corresponding null scenario. Because these tests are not valid in that setting, their power is not comparable to that of the other methods.
